# Investigating the role of acetylcholine in attention and perceptual decision-making using donepezil

**DOI:** 10.64898/2026.11.30.770346

**Authors:** Lauryn Foster, Shea Heaney, Fabio Ferrandes, Lara Biller, Elena Stich, Naqibullah Rahimi, Aidan Hurst, Barbara Robinson, Yasmin Ratcliffe, Polytimi Frangou

## Abstract

Acetylcholine plays an important role in attention and sensory processing, but the effects of enhancing cholinergic signalling on distinct attentional processes and perceptual decision-making remain unclear. Here, we investigated whether pharmacological cholinergic enhancement with donepezil influences attentional performance and the cognitive processes underlying perceptual decisions in healthy adults (n=40). We analysed data from two double-blind, placebo-controlled crossover studies, in which participants performed the Attention Network Task (ANT) following administration of donepezil (10 mg in Study 1; 5 mg in Study 2) or placebo. We assessed the effects of donepezil on cueing and congruency effects using linear mixed-effects models and employed hierarchical drift-diffusion modelling (HDDM) to distinguish changes in sensory evidence accumulation, decision thresholds and non-decision time. Donepezil did not selectively modulate attentional processes, despite numerically accelerating reaction times overall. HDDM revealed reduced boundary separation under donepezil in Study 1, particularly for incongruent stimuli, suggesting that participants required less accumulated evidence before committing to a decision. Our findings suggest that cholinergic enhancement may not selectively improve attentional performance in healthy adults but may influence the amount of evidence required for perceptual decisions, rather than the rate of sensory evidence accumulation.

## Introduction

Acetylcholine (ACh) is a key neuromodulator involved in attention, learning and memory^1,2^. Cholinergic signalling influences sensory processing through its effects on cortical excitability, synaptic transmission and the balance between bottom-up sensory input and top-down expectations. Disruption of cholinergic neurotransmission has been implicated in cognitive deficits associated with neurological and psychiatric disorders, including Alzheimer’s disease, Parkinson’s Disease and schizophrenia^3–5^. Accordingly, pharmacological enhancement of cholinergic signalling is of considerable clinical interest. However, the contribution of ACh to distinct components of attention and perceptual decision-making in healthy individuals remains incompletely understood.

Attention comprises several functionally dissociable processes. Posner and Petersen’s attentional network model distinguishes three systems: alerting, orienting and executive attention^6^. Alerting refers to maintaining readiness to respond to incoming stimuli, orienting involves directing attention towards relevant information, and executive attention supports the resolution of conflicting information. These processes can be investigated using the Attention Network Task (ANT), which combines spatial cueing and flanker paradigms to manipulate attentional demands^7^. The ANT therefore provides a framework for investigating whether pharmacological interventions selectively modulate attentional processing or produce more general changes in behavioural performance.

Previous pharmacological studies have implicated cholinergic neurotransmission particularly in spatial orienting. Scopolamine, a muscarinic antagonist, impairs attentional reorienting^8^, whereas nicotine, a nicotinic agonist, can facilitate reorienting following invalid spatial cues^9^. However, other studies have failed to identify selective effects of cholinergic manipulation on orienting attention in the ANT despite observing changes in overall reaction time^10,11^. Thus, whether cholinergic enhancement primarily affects specific attentional processes or more general aspects of task performance remains uncertain.

An important consideration is the pharmacological mechanism employed. Previous studies have frequently used receptor-specific agonists or antagonists, whereas donepezil, an acetylcholinesterase inhibitor commonly prescribed in neurodegenerative disorders characterised by cholinergic deficit, increases the availability of endogenous ACh by inhibiting its enzymatic breakdown. Consequently, its effects may differ from those observed following receptor-specific manipulations. Furthermore, conventional ANT indices are derived from reaction-time differences between experimental conditions and may therefore be insensitive to relatively uniform changes in response speed. Importantly, reaction times alone cannot distinguish whether changes in performance reflect more efficient sensory processing, altered decision thresholds or changes in non-decision processes, such as sensory encoding and motor execution. Computational approaches, such as drift-diffusion modelling, offer a means of distinguishing these mechanisms by decomposing perceptual decisions into the rate of sensory evidence accumulation, the amount of evidence required to commit to a response and non-decision time.

Here we investigated the effects of pharmacological cholinergic enhancement on attention and perceptual decision-making in healthy adults. We analysed ANT performance following donepezil and placebo administration across two separate, double-blind, placebo-controlled crossover studies. We used hierarchical drift-diffusion models to examine whether cholinergic enhancement influences the processes underlying perceptual decisions. We hypothesised that donepezil would enhance attentional performance, particularly covert orienting, and increase the rate of sensory evidence accumulation. By combining behavioural and computational approaches, we sought to determine whether cholinergic enhancement selectively modulates attentional processes or influences the decision-making mechanisms underlying task performance.

## Methods

### Participants

We used data from two separate double-blind, placebo-controlled crossover studies investigating the effects of cholinergic enhancement with donepezil on the ANT in healthy adults. The studies included neuroimaging (Study 1), neurophysiology (Study 2) and other behavioural tasks, which are not discussed here.

Across both studies, we recruited 40 healthy adults (aged 18-40; Study 1: 20 participants, 12 female and 8 male; Study 2: 20 participants, 13 male and 7 female), who were eligible to receive donepezil and, in Study 1, domperidone. We did not collect ANT data in either session for two participants and on one session (donepezil) in one participant in Study 1 (two due to sickness following donepezil administration and one due to technical reasons). The final dataset therefore comprised 17 participants with complete crossover data and one contributing a single placebo session from Study 1, alongside 20 participants with complete crossover data from Study 2, a total of 38 participants. Behavioural data from Study 1 were previously analysed to relate variability in orienting attention to changes in resting-state functional connectivity following donepezil administration^12^.

All participants provided written informed consent. Ethical approval was granted by the Central University Research Ethics Committee (CUREC; MS IDREC reference R75163/RE005).

### Pharmacological intervention and experimental design

Both studies employed a within-participant crossover design, with participants receiving donepezil and placebo in separate experimental sessions. Treatment order was randomised and counterbalanced, with participants and researchers blinded to treatment allocation. Sessions were separated by at least seven days.

Participants received 10 mg donepezil in Study 1 and 5 mg donepezil in Study 2. In Study 1, participants additionally received 10 mg domperidone in both experimental sessions to minimise peripheral adverse effects. Donepezil reaches peak plasma concentrations approximately 3–5 hours following oral administration and has an elimination half-life of approximately 70 hours^13^. In both studies, the ANT was scheduled approximately four hours after drug administration.

### Attentional Network Task

Attentional performance was assessed using the ANT^7^, which combines spatial cueing and flanker paradigms to manipulate alerting, orienting and executive attention (Figure 1).

**Figure 1.**
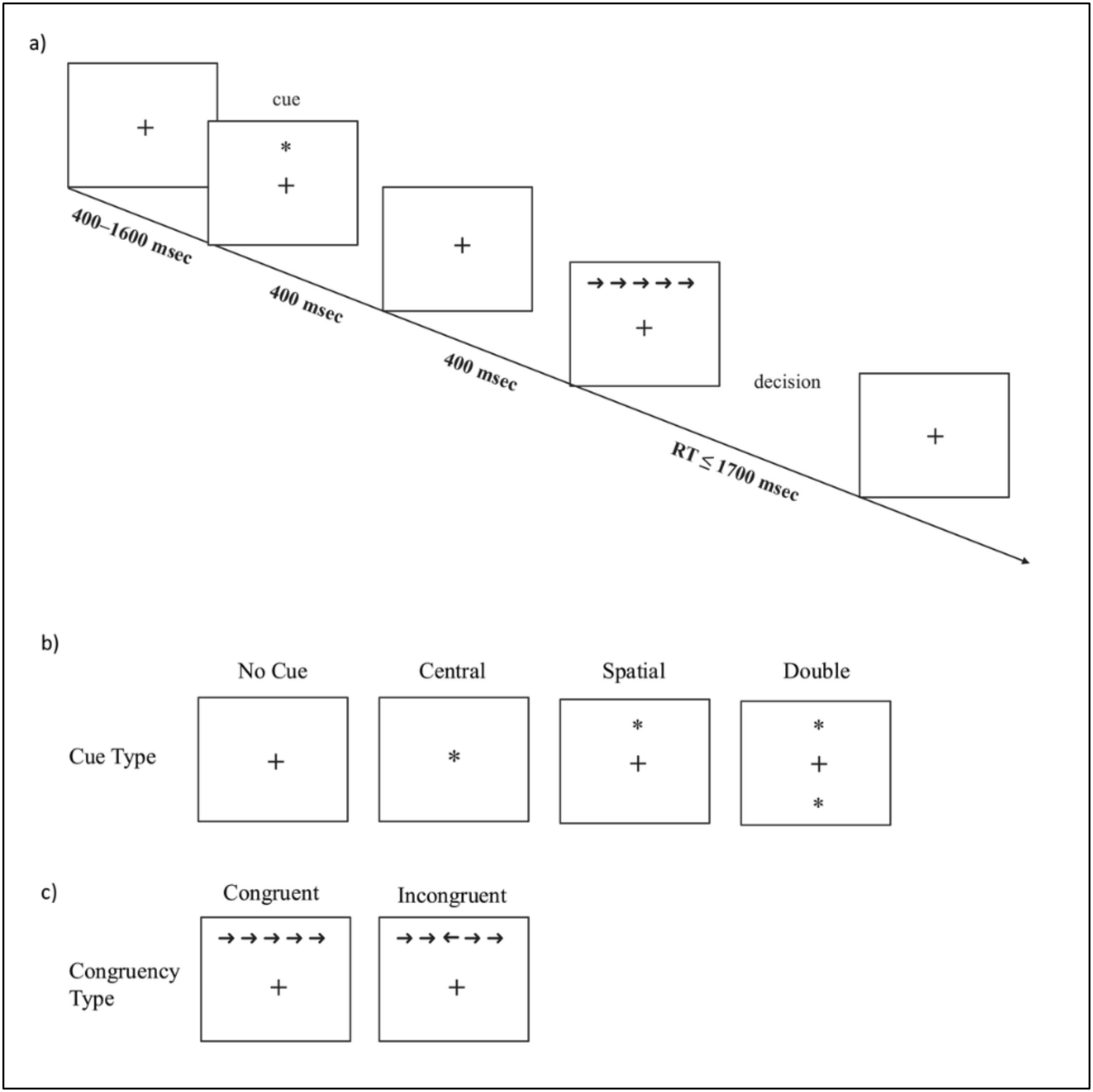
Attentional Network Task (ANT) (a) Schematic illustration of the trial sequence. Participants indicated the direction of a central target arrow as quickly and accurately as possible. (b) Four cue types were presented: no cue, centre cue, double cue and spatial cue. (c) For analysed trials, target arrows were accompanied by congruent or incongruent flankers. Figure adapted from Fan et al. (2002).

Participants identified the direction of a central target arrow using left or right keyboard responses as quickly and accurately as possible. The target appeared above or below a fixation cross and was accompanied by flankers that were neutral (horizontal lines), congruent (arrows pointing in the same direction) or incongruent (arrows pointing in the opposite direction).

Each trial was preceded by one of four cue conditions: no cue, centre cue, double cue or spatial cue. The centre cue provided temporal information about target onset, the double cue indicated both possible target locations, and the spatial cue indicated the location at which the target would appear.

Participants completed three blocks of 96 trials (288 trials per session). The fully crossed factorial design included cue type (4), target location (2), flanker direction (2) and congruency (3), yielding 48 trial types presented six times per session. The task was implemented using the Python package psychometric-tests (version 0.1.1; Yeoh, 2021)^14^.

### Behavioural data preprocessing

Behavioural data were processed using custom MATLAB scripts. Trial-level data were concatenated across the three ANT blocks for each participant and experimental session. Trials without recorded reaction times were excluded, and reaction-time outliers were identified using Grubbs’ test (Grubbs, 1969), applied separately to each participant’s reaction-time distribution for each session, and excluded.

Response accuracy was coded as a binary variable, and mean reaction times (from correct trials) and error rates were calculated for each participant, drug condition (donepezil, placebo), cue type (no cue, central, double, spatial) and flanker congruency (congruent, incongruent) condition. While we collected trials for a neutral congruency condition (horizontal lines), we did not include these trials in our analyses, in line with O’Callaghan et al. (2021)^15^.

### Behavioural statistical analysis

Behavioural performance was analysed using linear mixed-effects models in JASP (version 0.99.0)^16^ with reaction time (RT) and error rate (ER) in separate models. Fixed effects were evaluated using Type III tests with Satterthwaite approximations to the degrees of freedom. To investigate whether donepezil influenced attentional processing, models included drug (donepezil, placebo), cue type (centre, double, no cue, spatial), congruency (congruent, incongruent) and their interactions as fixed effects, with subject included as a random-effects grouping factor. We further tested whether drug effects differ between the two studies due to the different dose of donepezil, using an LME with drug, study and their interaction as fixed effects factors in our models. Where applicable, planned contrasts were adjusted for multiple comparisons using the Holm procedure. Statistical significance was assessed at p < .05.

### Hierarchical drift-diffusion modelling

To investigate whether cholinergic enhancement influenced the cognitive processes underlying perceptual decisions, we used hierarchical drift-diffusion modelling (HDDM) of reaction-time and accuracy data, following the approach of O’Callaghan et al. (2021)^15^.

The drift-diffusion model decomposes decision-making into drift rate (v), representing the rate of sensory evidence accumulation; boundary separation (a), representing the evidence threshold required for a decision; and non-decision time (t), encompassing sensory encoding and motor execution. Hierarchical Bayesian estimation generates posterior distributions of these parameters at individual and group levels.

Drug, stimulus congruency (congruent and incongruent) and study were incorporated into the estimation of condition-specific parameters. Three models were evaluated, following O’Callaghan et al. (2021): one allowing drift rate to vary across conditions, while holding boundary separation constant; one allowing boundary separation to vary while holding drift rate constant; and one allowing both parameters to vary. Non-decision time was estimated across congruency conditions, separately by study and drug condition.

Models were implemented using HDDM version 1.0.1 (Wiecki et al., 2013)^17^ in Python 3.7. A stimulus-coding approach was used, with leftward and rightward target directions and responses coded as 0 and 1, respectively. The starting point (z) was fixed at 0.5, assuming no initial response bias. Three independent Markov chain Monte Carlo (MCMC) chains were run per model, each comprising 95,000 iterations, with the first 35,000 discarded as burn-in and a thinning interval of 5. This yielded 12,000 retained posterior samples per chain (36,000 across chains per model). An outlier probability of 5% was specified.

Model convergence was assessed using the Gelman–Rubin R-hat statistic, with a model considered to have achieved satisfactory convergence if all parameter R-hat values were below 1.1. Model fit was assessed using posterior predictive checks, comparing model-generated reaction-time distributions with the observed behavioural data.

Differences between drug conditions were quantified using the percentage overlap between posterior probability distributions (P)^15^, with overlap below 5% considered evidence of a credible difference. Posterior distributions were compared separately for congruent and incongruent stimuli within each study.

## Results

### Donepezil does not improve performance on the ANT

First, we replicated the main findings of the ANT as reported previously^7^. An LME model with drug, cue type and stimulus congruency as fixed factors across both studies on reaction times showed a significant cue × congruency interaction (F(3, 474.36) = 6.71, p < .001), as well as a significant main effect of cue (F(3, 474.36) = 251.43, p < .001) and congruency (F(1, 37.19) = 365.91, p < .001) (Figure 2a). We did not find a difference between drugs in the way cue and congruency affected reaction times (drug × cue: F(3, 474.36) = 0.80, p = .493; drug × congruency: F(1, 480.32) = 0.02, p = .886; drug × cue × congruency: F(3, 474.36) = 0.54, p = .654). Participants responded numerically faster under donepezil (mean ± SD for donepezil: 547.11 ± 78.60ms; placebo: 564.87 ± 77.76ms), however the main effect of drug was not significant (F(1, 36.60) = 3.31, p = .077) (Figure 2b). We tested whether this effect was dependent on drug dose with an LME model with study and drug as fixed factors on reaction times. Neither the main effect of drug (F(1, 34.78) = 3.78, p = .060) nor the drug x study interaction (F(1, 34.78) = 0.37, p = .547) were significant, while participants in Study 1 were faster overall (main effect of study: F(1, 35.32) = 21.76, p < .001).

**Figure 2:**
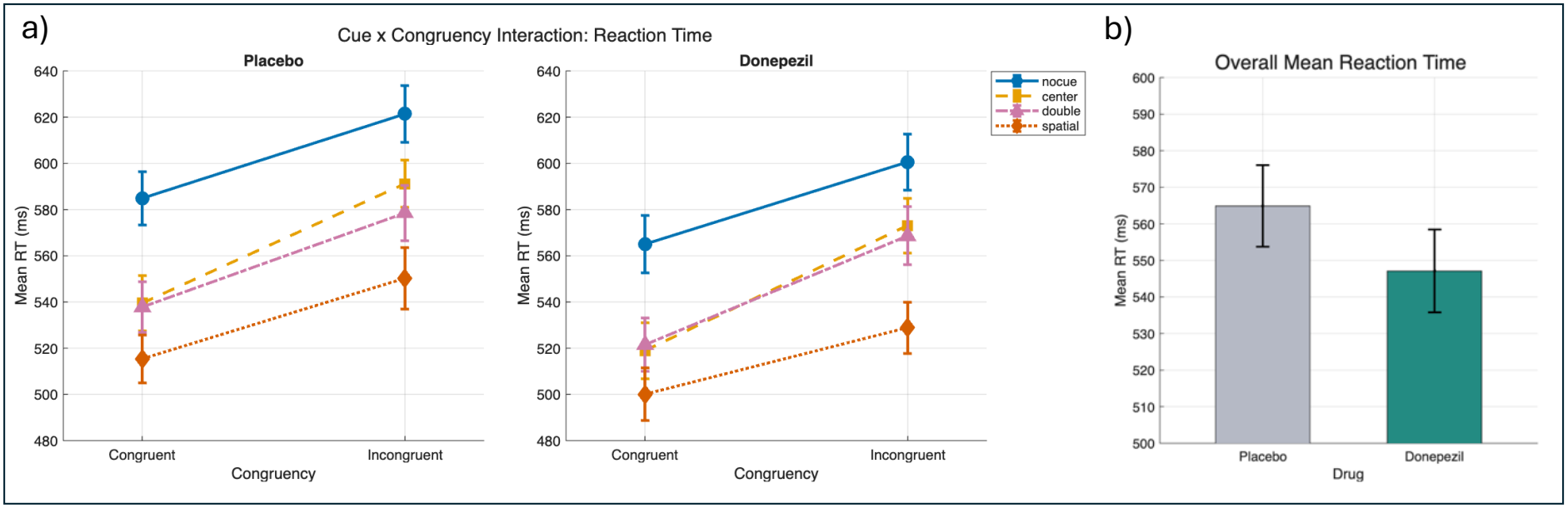
Effects of donepezil on reaction time in the ANT. (a) Mean reaction times (RTs) across congruent and incongruent trials for each cue condition (no cue, centre, double, and spatial), shown separately for placebo and donepezil. (b) Overall mean RTs under placebo and donepezil, averaged across cue and congruency conditions. Error bars represent ±1 standard error of the mean (SEM). Neutral trials were excluded from all analyses shown.

**Figure 3.**
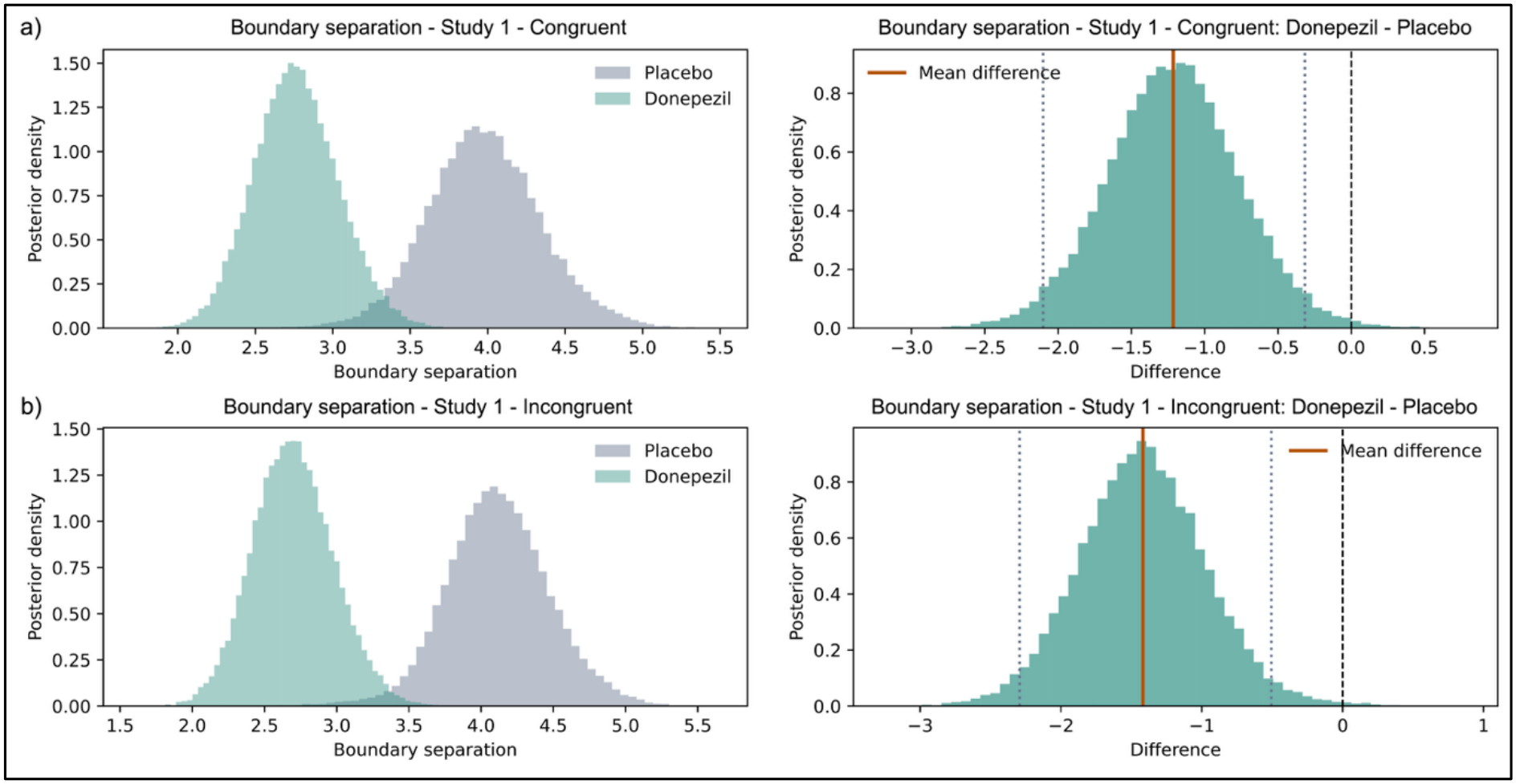
Effects of donepezil on boundary separation in Study 1. Posterior distributions of the boundary separation parameter, *a*, under placebo and donepezil for (a) congruent and (b) incongruent trials. Left panels show condition-specific posterior distributions, while right panels show the posterior distributions of the difference between donepezil and placebo. Solid vertical lines indicate the posterior mean differences, and dashed lines indicate the reference value of zero. Dotted lines indicate the credible interval bounds.

Similarly, an LME model with drug, cue type and stimulus congruency as fixed factors across both studies on error rates showed a significant cue × congruency interaction (F(3, 547.27) = 4.58, p = .004), as well as a significant main effect of cue (F(3, 547.27) = 6.13, p < .001) and congruency (F(1, 40.03) = 57.69, p < .001) (Supplementary Figure 1a). We did not find a difference between drug in the way cue and congruency affected error rates (drug × cue: F(3, 547.27) = 0.91, p = .437; drug × congruency: F(1, 548.42) = 0.81, p = .367; drug × cue × congruency: F(3, 547.27) = 0.29, p = .834) or in overall error rates (main effect of drug: F(1, 144.87) = 0.21, p = .647). We tested whether the drug effect was dependent on dose with an LME model with study and drug as fixed factors on error rates. Neither the main effect of drug (F(1, 168.61) = 0.23, p = .634) nor the drug x study interaction (F(1, 168.61) = 1.23, p = .269) were significant, while we did not observe a significant main effect of study (F(1, 36.44) = 2.68, p = .110).

Together, these findings demonstrate robust effects of cueing and stimulus congruency, with no significant effects of donepezil on attentional performance, despite numerically faster reaction times under donepezil.

### Donepezil reduces boundary separation for incongruent stimuli

We next investigated whether cholinergic enhancement influenced latent decision-making processes using HDDM. Only the model allowing both drift rate (*v*) and boundary separation (*a*) to vary across study, drug and stimulus congruency conditions demonstrated satisfactory convergence (all R-hat < 1.1). Posterior predictive checks indicated good correspondence between observed and predicted drug-related reaction-time differences (observed: −16.9 ms; predicted: −18.3 ms), with an absolute discrepancy of 1.5 ms. The observed difference fell within the 95% posterior predictive interval (−22.0 to −15.2 ms).

In Study 1, donepezil was associated with reduced boundary separation (*a*) for incongruent stimuli (posterior distributions overlap *P* = 3.06%), indicating participants required less accumulated evidence before committing to a decision during perceptual conflict. A similar reduction was observed for congruent stimuli, although posterior overlap was above the 5% threshold (*P* = 5.88%). This was not observed in Study 2, where the parameter for boundary separation (*a*) was increased for donepezil, however the posterior distributions overlapped more than 5% for both congruent (*P* = 6.99%) and incongruent (*P* = 10.99%) stimuli (Supplementary figure 2). Full posterior contrast estimates and associated credible intervals can be found in Supplementary Table 1.

In both studies, no credible differences were observed for drift rate (*v*) (Study 1: congruent, *P* = 37.01%; incongruent, *P* = 13.72%; Study 2: congruent, *P* = 13.72%; incongruent, *P* = 15.64%) (Supplementary Figure 3) or non-decision time (*t*) (Study 1: *P* = 26.43%; Study 2: *P* = 6.22%) (Supplementary Figure 4).

Together, these findings suggest that a higher-dose of donepezil in Study 1 (10mg) may have reduced the evidence threshold required for perceptual decisions, particularly during incongruent trials, consistent with the numerically faster reaction times observed in the behavioural analyses. However, this effect was not present in Study 2, where a lower dose of donepezil was used (5mg).

## Discussion

Here we asked whether donepezil, a cholinesterase inhibitor, improves attentional processes in healthy adults by measuring their performance on the ANT following donepezil vs. placebo administration. First, we replicated the effects of cue, congruency and cue × congruency on reaction times and error rates across drug conditions, in line with the original paper^7^. Second, we found no evidence of enhanced attentional processing under donepezil, as indicated by the lack of interactions with the factor of drug for reaction times or error rates, suggesting no detectable selective modulation of attentional processes under cholinergic potentiation.

Reaction times and accuracy alone cannot distinguish the cognitive mechanisms underlying behavioural performance. Faster responses may reflect more efficient sensory evidence accumulation, reduced response caution or changes in sensory encoding and motor execution. Drift-diffusion models provide a computational framework for separating these processes by modelling perceptual decisions as the accumulation of noisy sensory evidence towards a decision threshold^18^. ANT data have previously been analysed using HDDM^15^, showing slower drift rates (*v*) and reduced boundary separation (*α*) in patients with cholinergic deficits compared to healthy controls. Our study used the same approach to test for the effects of pharmacological cholinergic enhancement in healthy adults. We hypothesized that under donepezil participants would show increased drift rate (*v*), suggesting faster information accumulation during perceptual decisions. Our hierarchical drift-diffusion modelling revealed reduced boundary separation (*α*) under donepezil in Study 1, particularly during perceptual conflict, suggesting participants required less evidence before reaching a decision under 10mg donepezil compared to placebo. This was not, however, accompanied by a credible change in drift rate (*v*), suggesting the boundary separation (*α*) reduction may be reflecting a change in decision caution, rather than in evidence accumulation efficiency.

One possible explanation for the reduction in boundary separation under donepezil is that cholinergic enhancement improves the signal-to-noise ratio of sensory processing. ACh has been proposed to enhance the representation of behaviourally relevant sensory information by increasing the influence of incoming sensory inputs relative to background activity and internally generated signals^1,2^. Although enhanced sensory signal-to-noise ratio would typically be expected to increase drift rate, improved sensory representations could also influence the amount of evidence participants require before committing to a decision. The present findings may also be considered in the context of theoretical accounts proposing that ACh influences how sensory information is weighted during perceptual inference. Yu and Dayan (2005) proposed that ACh signals expected uncertainty, reducing reliance on prior expectations when learned predictive relationships are unreliable and increasing the relative influence of incoming sensory evidence^19^. Although this framework does not directly predict changes in drift-diffusion parameters, it suggests a potential role for cholinergic signalling in how information is used to guide perceptual decisions. Our observation of reduced boundary separation under donepezil in Study 1, particularly during incongruent trials where conflicting directional information increases response competition, suggests that cholinergic enhancement may influence decision caution rather than the efficiency of sensory evidence accumulation in the presence of higher conflict. However, this interpretation remains speculative, as the present task did not directly manipulate expected uncertainty.

Reduced boundary separation was only present in Study 1, where we administered 10mg donepezil, whereas the direction of the estimated effect was reversed in Study 2 (5mg), although the posterior overlap did not meet our predefined criterion for a credible drug-related difference. This may reflect that the effects of cholinergic enhancement on perceptual decision-making depend on the degree of cholinergic potentiation. Indeed, cholinergic modulation of cognitive functions has been proposed to follow an inverted-U relationship^19^, whereby the effects of increasing cholinergic signalling depend on the baseline cholinergic state and may not scale linearly with dose. Further, recent work did not find an improvement in ANT performance with donepezil in patients with Parkinson’s^20^, suggesting that the ANT may potentially be suboptimal for teasing apart the effect of cholinesterase inhibitors on attention independent of whether this is studied in patients with cholinergic deficit or in healthy controls.

Overall, while we did not observe improved performance in the ANT under donepezil, our HDDM analysis suggests that cholinergic potentiation may be influencing how much evidence is required for a decision, rather than accelerating information accumulation. Future studies using tasks that specifically target decision making processes in combination with pharmacological interventions may offer valuable insights in the mechanisms by which a commonly prescribed drug influences cognition.

## Supplementary Material

**Supplementary Figure 1.**
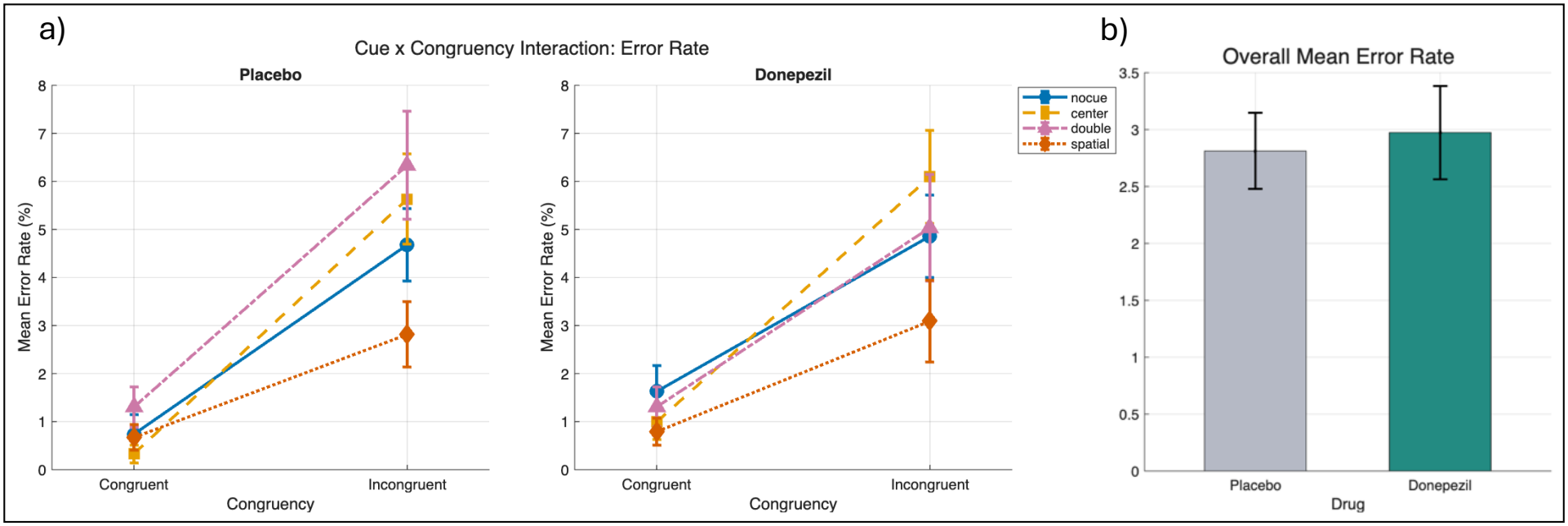
Effects of donepezil on error rate in the Attention Network Test (ANT). (a) Mean error rates (ERs) as percentages across congruent and incongruent trials for each cue condition (no cue, centre, double, and spatial), shown separately for placebo and donepezil. (b) Overall mean ERs under placebo and donepezil, averaged across cue and congruency conditions. Error bars represent ±1 standard error of the mean (SEM). Neutral trials were excluded from all analyses shown.

**Supplementary Figure 2.**
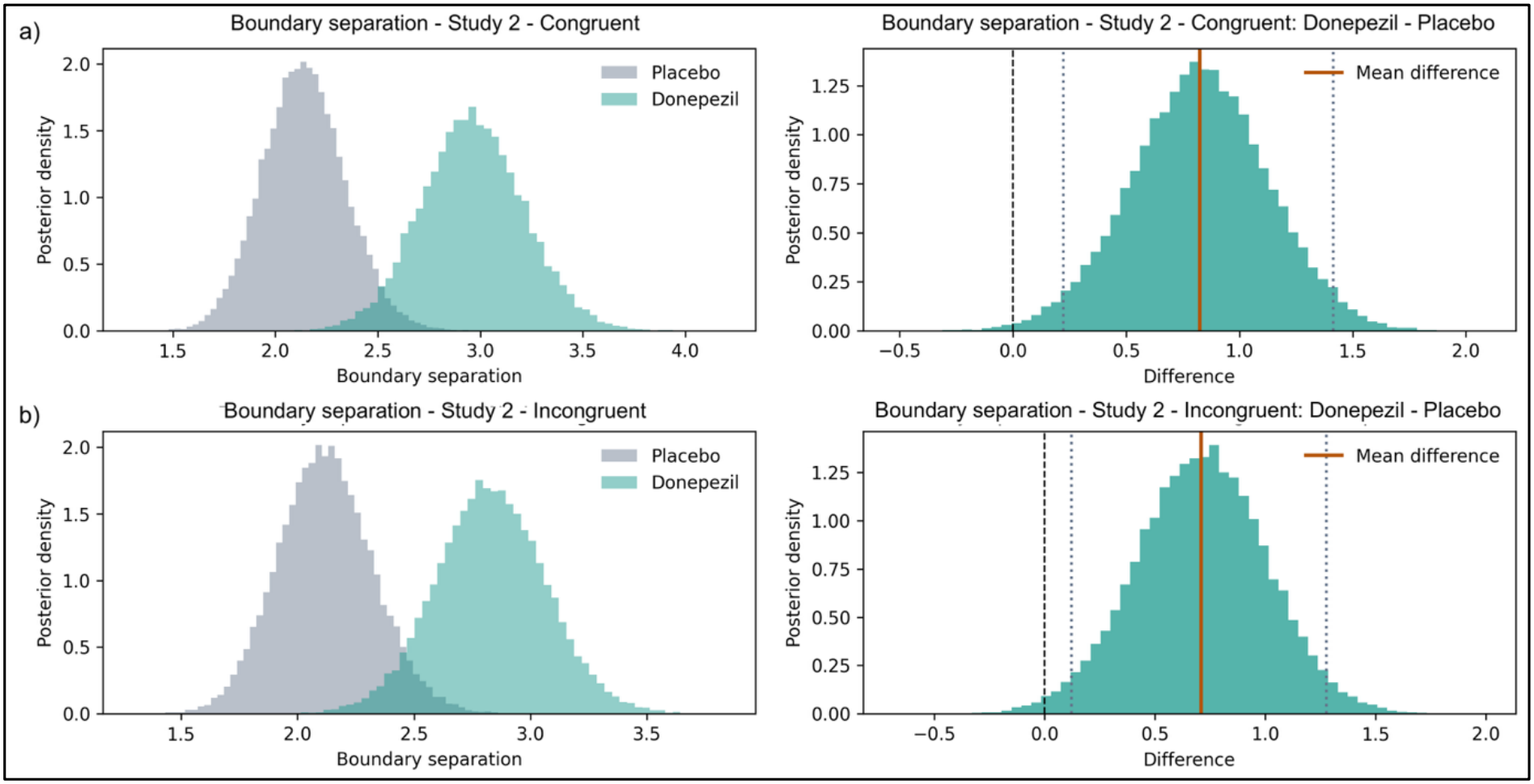
Effects of donepezil on boundary separation in Study 2. Posterior distributions of the boundary separation parameter, *a*, under placebo and donepezil for (a) congruent and (b) incongruent trials. Left panels show condition-specific posterior distributions, while right panels show the posterior distributions of the difference between donepezil and placebo. Solid vertical lines indicate the posterior mean differences, and dashed lines indicate the reference value of zero. Dotted lines indicate the credible interval bounds.

**Supplementary Figure 3.**
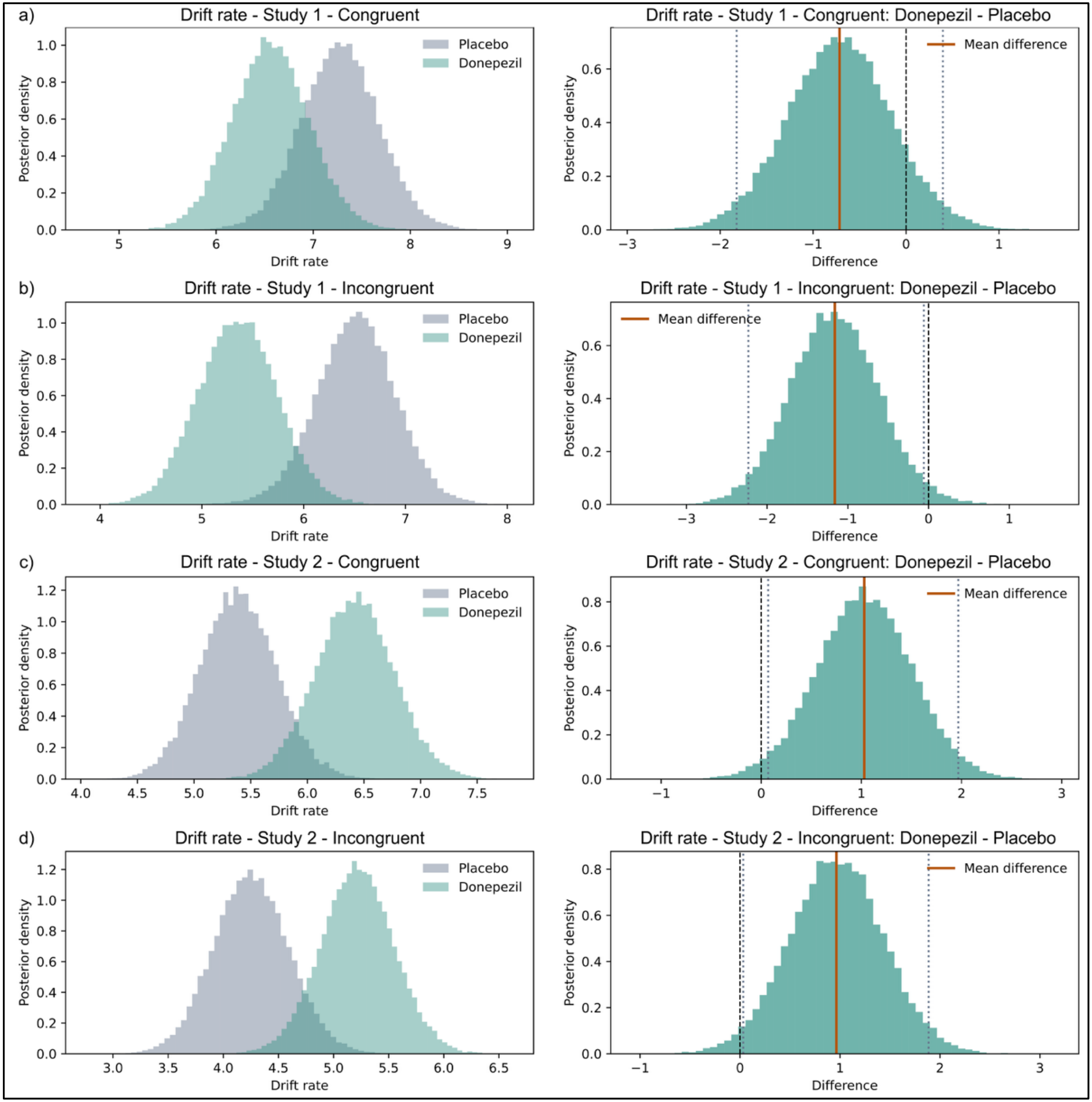
Effects of donepezil on drift rate in Studies 1 and 2. Posterior distributions of the drift rate parameter, *v*, under placebo and donepezil in Study 1 for (a) congruent and (b) incongruent trials, and in Study 2 for (c) congruent and (d) incongruent trials. Left panels show condition-specific posterior distributions, while right panels show the posterior distributions of the difference between donepezil and placebo. Solid vertical lines indicate the posterior mean differences, and dashed lines indicate the reference value of zero. Dotted lines indicate the credible interval bounds.

**Supplementary Figure 4.**
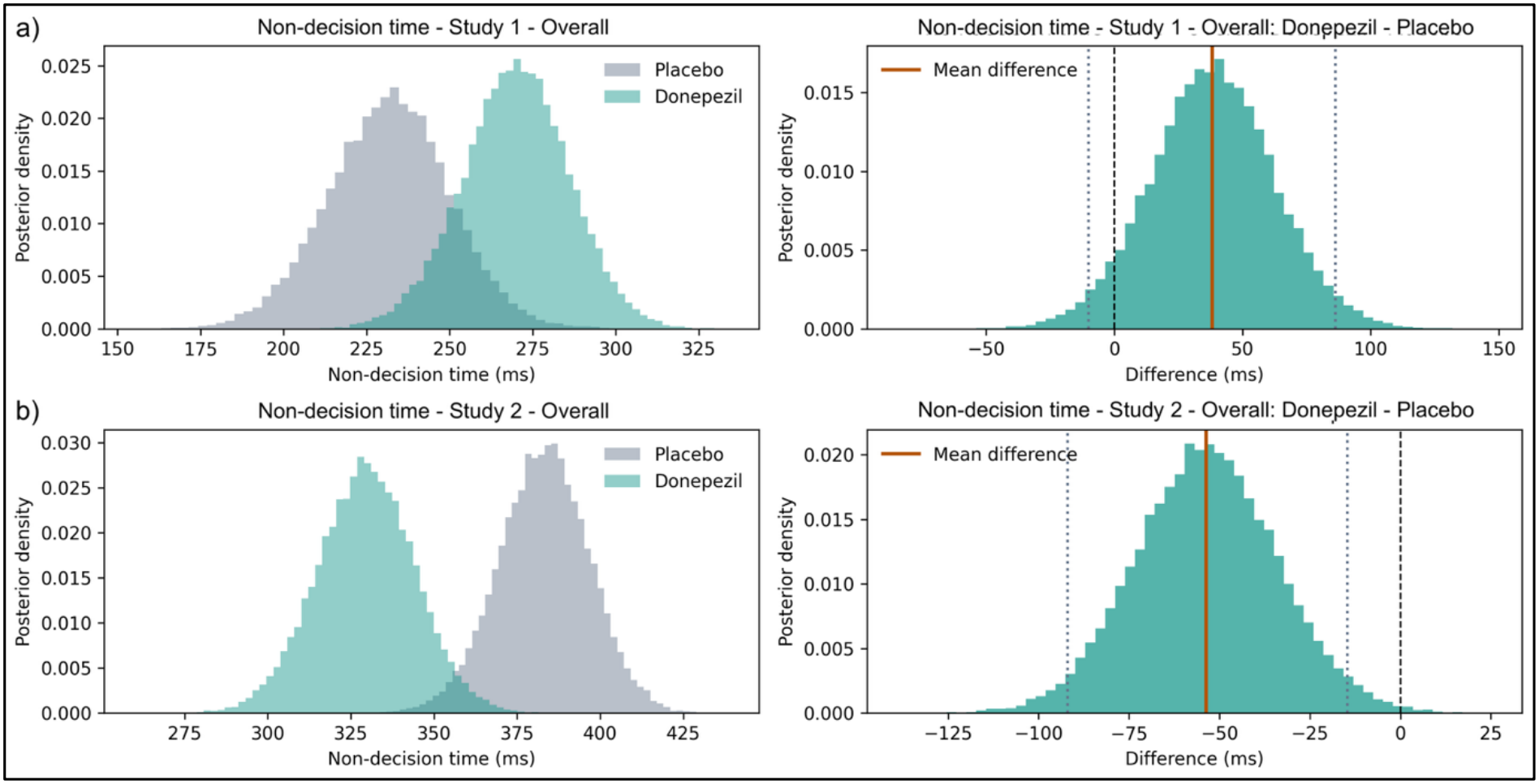
Effects of donepezil on non-decision time in Study 1 and 2. Posterior distributions of the non-decision time parameter, *t*, under placebo and donepezil for (a) Study 1 and (b) Study 2. Left panels show condition-specific posterior distributions, while right panels show the posterior distributions of the difference between donepezil and placebo. Solid vertical lines indicate the posterior mean differences, and dashed lines indicate the reference value of zero. Dotted lines indicate the credible interval bounds.

**Supplementary Table 1:** HDDM posterior contrast results.

| **Parameter** | **Study** | **Condition** | **Donepezil mean** | **Placebo mean** | **Difference mean** | **CI 2.5** | **CI 97.5** | **P Donepezil greater** | **P Donepezil lower** | **Posterior overlap (%)** |
|---|---|---|---|---|---|---|---|---|---|---|
| Drift rate | 1 | Congruent | 6.561 | 7.277 | -0.716 | -1.824 | 0.396 | 0.100 | 0.900 | 37.010 |
| Drift rate | 1 | Incongruent | 5.352 | 6.514 | -1.161 | -2.231 | -0.059 | 0.020 | 0.980 | 13.722 |
| Drift rate | 2 | Congruent | 6.421 | 5.392 | 1.029 | 0.070 | 1.967 | 0.982 | 0.018 | 13.721 |
| Drift rate | 2 | Incongruent | 5.218 | 4.254 | 0.964 | 0.032 | 1.887 | 0.979 | 0.021 | 15.642 |
| Boundary separation | 1 | Congruent | 2.765 | 3.980 | -1.215 | -2.102 | -0.317 | 0.005 | 0.995 | 5.878 |
| Boundary separation | 1 | Incongruent | 2.699 | 4.117 | -1.418 | -2.294 | -0.507 | 0.003 | 0.997 | 3.064 |
| Boundary separation | 2 | Congruent | 2.964 | 2.140 | 0.824 | 0.222 | 1.414 | 0.996 | 0.004 | 6.991 |
| Boundary separation | 2 | Incongruent | 2.830 | 2.120 | 0.709 | 0.123 | 1.277 | 0.991 | 0.009 | 10.990 |
| Non-decision time | 1 | Overall | 269.852 | 231.607 | 38.245 | -10.078 | 86.162 | 0.941 | 0.059 | 26.427 |
| Non-decision time | 2 | Overall | 329.417 | 383.049 | -53.631 | -92.040 | -14.622 | 0.004 | 0.996 | 6.218 |

